# Carbamazepine and GS967/Prax-330 reduce neuronal excitability in neonatal pyramidal neurons with *Kcnq2* loss-of-function *ex vivo*

**DOI:** 10.64898/2026.11.29.770042

**Authors:** Bowen Hou, Anastasios V. Tzingounis

## Abstract

Loss-of-function variants in KCNQ2, which encode a member of the voltage-gated potassium channel family, lead to developmental and epileptic encephalopathy (DEE). Currently, treatment options for KCNQ2 DEE are limited, but voltage-gated sodium channel blockers have helped control seizures in some patients. Here, we investigated whether different type of voltage-gated sodium channel blockers could mitigate neuronal hyperexcitability in KCNQ2 loss of function mouse models. To measure neuronal activity, we crossed a calcium reporter line with *Kcnq2* conditional knockout mice and *Kcnq2^H228R/+^* knock-in mice, a DEE mouse model, and performed mesoscale calcium fluorescence imaging in forebrain slices under elevated extracellular potassium concentrations. Both mouse models exhibited multifocal and spreading calcium activity across the hippocampus and neocortex. The anti-epileptic drug carbamazepine (CBZ, 60-100 μM) significantly reduced calcium signal amplitude and duration across all brain regions in *Kcnq2* knockout mice, though with region-specific effects. However, CBZ had limited impact on calcium wave propagation velocity. GS967/Prax-330, an inhibitor of persistent late voltage-gated sodium currents, similarly reduced calcium signal amplitude and duration but more effectively prevented calcium wave propagation. In particular, GS967 eliminated calcium signal propagation in approximately 50% of samples and substantially reduced velocity in another 30%. GS967 also effectively reduced excitability of CA3 pyramidal neurons from *Kcnq2^H228R/+^* mice, neurons expressing the dominant-negative KCNQ2 variant H228R. These findings suggest that voltage-gated sodium channel blockers, particularly those targeting persistent late sodium currents, might represent an additional therapeutic strategy for KCNQ2-DEE, with GS967/Prax-330 demonstrating improved ability in limiting spreading activity compared to the conventional anti-epileptic compound carbamazepine.

## Introduction

KCNQ2 channels first gained clinical recognition when pathogenic variants were identified in patients with benign familial neonatal epilepsy (now termed self-limited familial neonatal epilepsy), an epilepsy syndrome characterized by seizures that typically resolve spontaneously within the first months of life (Jentsch, 2000). The clinical spectrum associated with KCNQ2 variants has since expanded with subsequent work identifying KCNQ2 pathogenic variants in patients with developmental and epileptic encephalopathy (DEE), a severe form of early-onset epilepsy with profound neurodevelopmental consequences that do not remit over time (Berg et al., 2021; Potashman et al., 2025; Maclaine et al., 2026). While seizures are present in some patients, the predominant early phenotype associated with KCNQ2 dysfunction, a growing body of evidence suggests that KCNQ2 variants may lead to autism spectrum disorders, sleep disturbances, and gastrointestinal issues, highlighting the broad neurological effect of these channels (Potashman et al., 2025; Maclaine et al., 2026).

Multiple studies have established that in the nervous system, KCNQ2 predominantly heterodimerizes with KCNQ3 to form voltage-gated potassium channels that mediate the non-inactivating M-current (Wang et al., 1998), a potassium conductance first identified in sympathetic ganglion neurons in 1980 (Brown and Adams, 1980). This current serves multiple key functions in neuronal physiology: it counteracts persistent sodium currents that would otherwise promote hyperexcitability (Golomb et al., 2006; Verneuil et al., 2020), and it limits repetitive action potential generation by mediating the medium and slow afterhyperpolarization and inducing spike frequency adaptation (Peters et al., 2005; Tzingounis and Nicoll, 2008; Laker et al., 2021). KCNQ2 channels demonstrate unique subcellular localization, with significant enrichment in axons, particularly at the axon initial segment, the site of action potential initiation, and nodes of Ranvier where they contribute to setting the resting membrane potential and subsequently the availability of voltage-gated sodium channels (Battefeld et al., 2014; Hu and Bean, 2018). Hyperpolarized axon membrane potential relieves voltage gated sodium channel inactivation. More recent work has also shown that KCNQ2 channels are also found in spines and dendrites regulating their excitability (Galvin et al., 2020; Gorlewicz et al., 2022; Malpotra et al., 2026).

The prevailing pathophysiological model assumes that pathogenic KCNQ2 variants compromise channel function, leading to alterations in axonal excitability and subsequent enhancement of network activity. This model has received strong support from animal studies, where either conditional deletion of *Kcnq2* or expression of disease-associated *Kcnq2* variants reproducibly generates neuronal hyperexcitability early in development and seizure phenotypes later in life (Peters et al., 2005; Singh et al., 2008; Soh et al., 2014; Milh et al., 2020; Biba-Maazou et al., 2022).

Although severe forms of KCNQ2 DEE are resistant to many pharmacological interventions, clinical work has suggested that patients carrying KCNQ2 variants benefit from the administration of voltage-gated sodium channel blockers such as carbamazepine (CBZ) and its analogs (Sands et al., 2016; Cornet et al., 2018; El Kosseifi et al., 2019; Millevert et al., 2026). This raises the possibility that targeting specific voltage-gated sodium channels might decrease network activity in neurons with dysfunctional KCNQ2 channels. Indeed, we recently reported that deletion of *Kcnq2* from neonatal forebrain pyramidal neurons leads to a multi-focal low-frequency oscillating activity, which can be blocked by the pan-voltage-gated sodium channel blocker tetrodotoxin (TTX) but not by fast synaptic transmission inhibitors (Hou et al., 2021). Additionally, application of a Nav1.6 toxin reduced the activity of L2/3 pyramidal neurons from *Kcnq2* knockout mice (Niday et al., 2017), further suggesting that targeting voltage-gated sodium channels might be a pathway forward for KCNQ2 DEE (see also Hill et al., 2022). Thus, in this study, we examined whether different types of sodium channel blockers (CBZ, GS967) can reduce hyperexcitability in *Kcnq2*-deficient pyramidal neurons from neonatal brains.

## Materials and Methods

### Animals

All experiments were performed according to the guidelines described in the National Institutes of Health Guide for the Care and Use of Laboratory Animals and were approved by the Institutional Animal Care and Use Committee of the University of Connecticut, Storrs.

We used the B6.129S2-*Emx1^tm1(cre)Krj^*/J mouse line (RRID:IMSR_JAX:005628) to drive Cre recombinase in forebrain excitatory neurons. We also used B6;129S6-Polr2a^Tn(pb-CAG-GCaMP5g,-tdTomato)Tvrd^/J mice (RRID:IMSR_JAX:024477| PC-G5-tdT) to express GCaMP5g in excitatory neurons in the presence of Cre recombinase (Gee et al., 2014). For our experiments, we used either *Emx1-cre::PC-G5-tdT::Kcnq2^+/+^* or *Emx1-cre::PC-G5-tdT::Kcnq2^f/f^* mice. Additionally, we also used *Kcnq2^H228R/+^* mice crossed with *Emx1-cre::PC-G5-tdT* mice to develop *Emx1-cre::PC-G5-tdT::Kcnq2^+/H228R^* mice. The *Kcnq2^+/H228R^* mice have been described recently (Springer et al, 2026). Genotypes were confirmed with PCR before each experiment. Experiments were performed without sex preference. Mice were provided food and water *ad libitum* and were kept in a 14:10 light/dark cycle.

### Acute brain slice preparation and electrophysiological recordings

Postnatal day 5 to 8 (P5–P8) mice were anesthetized using isoflurane (Baxter Healthcare). After ensuring mice were fully anesthetized, we euthanized them by decapitation. Brains were quickly dissected out of the skull, cerebella were then removed, and the remaining brain was placed in an ice-cold cutting solution consisting of: 26 mM NaHCO_3_, 210 mM sucrose, 10 mM glucose, 2.5 mM KCl, 1.25 mM NaH_2_PO_4_, 0.5 mM CaCl_2_, and 7 mM MgCl_2_. Horizontal slices 300 µm thick were prepared and placed in a holding chamber containing artificial cerebrospinal fluid (aCSF) consisting of the following: 125 mM NaCl, 26 mM NaHCO_3_, 2.5 mM KCl, 1 mM NaH_2_PO_4_, 1.3 mM MgCl_2_, 1.5 mM CaCl_2_, and 12 mM D-glucose. Slices were recovered at 35°C for 30 min, and then were left at room temperature (∼22°C) for ≥1 h before current-clamp electrophysiological recordings. Both cutting and aCSF solutions were saturated with 95% O_2_/5% CO_2_. Recordings were performed at 32–33°C using an in-line water heater.

Whole-cell recordings were obtained using electrodes pulled from thin-walled borosilicate glass capillaries (World Precision Instruments, Sarasota, FL) that had resistances of 3–5 MΩ when filled with recording solution. CA3 pyramidal neurons from the CA3 area were visually identified using infrared differential interference contrast optics (Olympus BX51WI, Olympus). Glass electrodes (resistance 3–5 MΩ) were filled with intracellular solution containing the following (in mM): 130 potassium methylsulfate, 10 KCl, 5 tris-phosphocreatine, 10 HEPES, 4 NaCl, 4 Mg_2_ATP, and 0.4 Na_4_GTP. The pH was adjusted to 7.2 to 7.3 with KOH. The extracellular solution contained the following (in mM): 125 NaCl, 26 NaHCO_3_, 2.5 KCl, 1 NaH_2_PO_4_, 1.3 MgCl_2_, 1.5 CaCl_2_, and 12 glucose, saturated with 95% O_2_ and 5% CO_2_. For current-clamp experiments membrane potential was kept between −60 and −65 mV by applying a small DC current. Bridge balance was engaged throughout the duration of the recordings. Data were acquired using a Multiclamp 700B amplifier (Molecular Devices) and digitized using the Digidata 1580A system (Molecular Devices). Data were low-pass filtered at 10 kHz and sampled at 50 kHz. Current-clamp experiments were analyzed using Clampfit (Molecular Devices).

### Acute brain slice imaging and analysis

For imaging, we used an Axioszoom V.16 (Zeiss) microscope with a PlanNeoFluar Z 1X, 0.25NA objective and a 56 mm working distance. We acquired 300 s (five minutes) movies using a 50 ms exposure time (6,000 frames). We recorded the images using an sCMOS camera (pco.edge 4.2) at a 500×512 pixel resolution and Micro-Manager 2.0 (https://micro-manager.org/). For each acquired TIFF file, we selected a region of interest (ROI) such as the CA3 region of the hippocampus or the anterior, medial, or posterior cortex to measure changes in calcium fluorescence using the Fiji-ImageJ built-in functions. Fluorescent images were then further analyzed using Axograph analysis software (v.1.7.5, https://axograph.com/). For all movies, we obtained the ΔF/F for each calcium event. For each calcium event, we measured its amplitude and duration (50% of the peak). ΔF/F calculations for two-dimensional plots and propagation values were conducted as previously described (Hou et al., 2021).

### Local field potential (LFP) recording and power analysis

We recorded LFPs from the CA3 region of the hippocampus using a microarray with eight bipolar electrodes (MicroProbes). Data were recorded through an RHD2000 multichannel amplifier with RHD2000 interface software (v1.5, Intan Technologies) at a 20K Hz sample rate. The raw data were filtered at a 0.5-1,300 Hz bandwidth using MATLAB (R2020b, Mathworks).

### Statistics

GraphPad Prism 8 software (GraphPad) was used to graph the data for statistical analyses. We used unpaired or paired Student’s t-tests, Mann-Whitney U non-parametric unpaired tests, or Wilcoxon paired tests. If the data failed normality tests, non-parametric tests were used.

## Results

The goal of this study was to determine whether different type of voltage-gated sodium channel blockers such as CBZ and GS967/Prax-330 can reduce neuronal excitability in forebrain conditional *Kcnq2* knockout mice and a *Kcnq2* DEE mouse model (*Kcnq2^+/H228R^*) (Springer et al., 2026). As with our previous studies, we deleted *Kcnq2* from excitatory neurons by crossing *Kcnq2^f/f^* mice to *Emx1-ires-cre* mice (Hou et al., 2021). We further bred these mice with PC-G5-tdT mice (Gee et al., 2014), allowing us to detect calcium activity in forebrain excitatory cells. For the remaining part of the manuscript, we refer to these mice as *Pyr:Kcnq2*.

We measured activity through changes in calcium fluorescence as imaged by GCamp5g, a calcium sensor with fast calcium binding kinetics (Gee et al., 2014). For our recordings we used 8 mM extracellular potassium, as it allowed us to investigate the effects of *Kcnq2* deletion across multiple regions in parallel and under the same stimulation conditions. Compared with our earlier study (Hou et al., 2021), we used slightly older animals (P5–P8 rather than P4–P7), as we obtained more robust LFP recordings from the CA3 region of the hippocampus at these ages.

As with our previous work, in the presence of 8 mM Ko, the slices showed multifocal and spreading calcium activity across the slices. Calcium activity was apparent across multiple regions migrating across the neocortex (Hou et al., 2021). Hence, as **Figure 1** shows, loss of KCNQ2 channels led to the emergence of large-amplitude and long-lasting calcium events across multiple areas. We found robust activity across the hippocampal formation as well as the posterior, medial, and anterior cortex. Considering that the pan-voltage-gated sodium channel blocker TTX eliminated all activity in *Pyr:Kcnq2* slices (Hou et al., 2021), we tested whether voltage-gated sodium channel blockers with differing properties are also effective at limiting the multi-focal activity. In particular, we examined whether voltage-gated sodium channels blockers could (i) mitigate the effect of KCNQ2 loss on the amplitude, duration, and event number of the calcium signal and (ii) limit the propagation and migration of the calcium signals across the neocortex.

**Figure 1.**
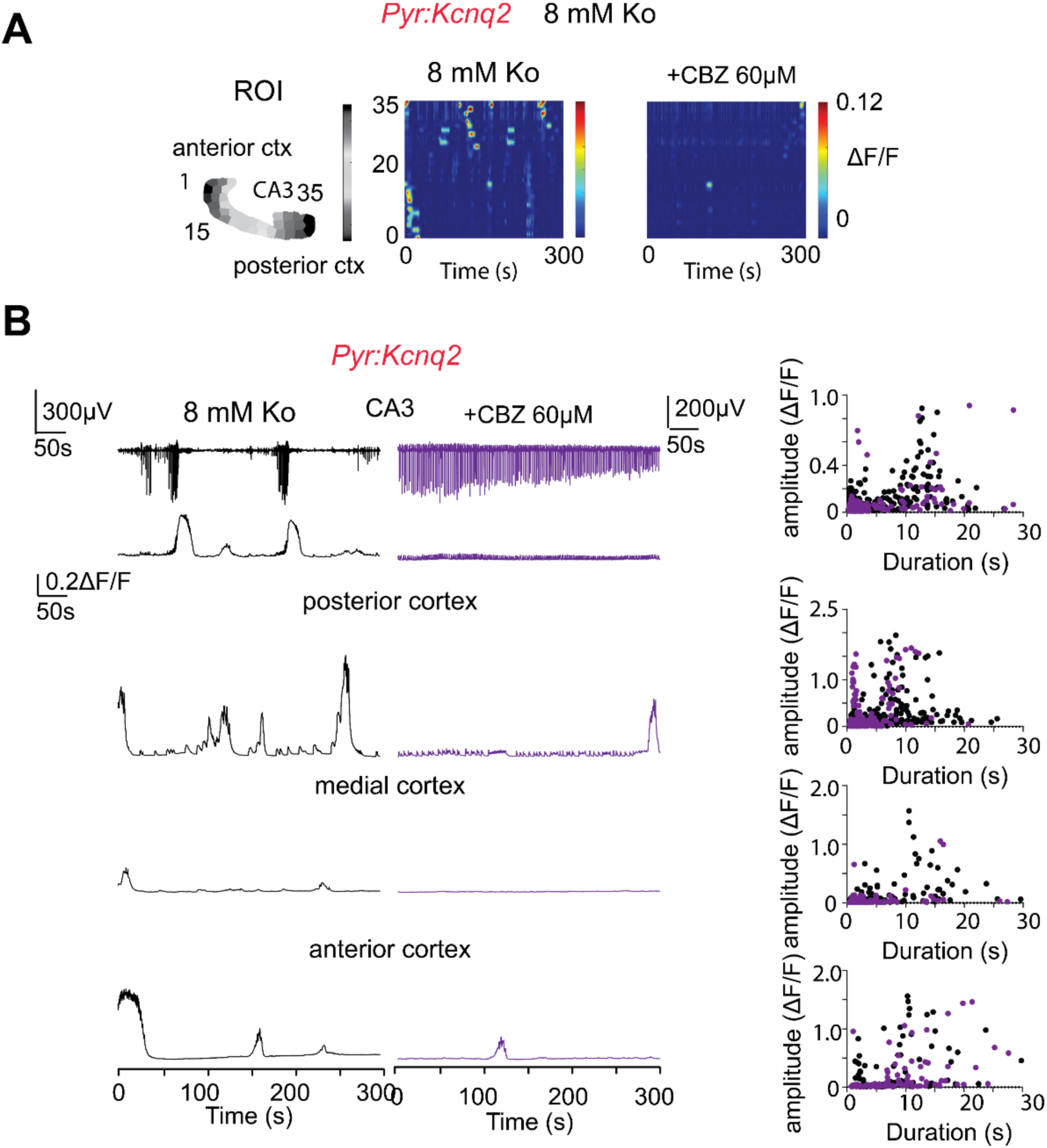
CBZ (60 µM) decrease population calcium activity in neonatal brain slices from *Kcnq2* deficient mice. (A) Panels showing an example of acute slices from *Pyr:Kcnq2* mice before and after 60 µM CBZ in the presence of 8mM Ko. Left panel shows hemispheres segmented into regions of interest (ROI). Middle and right panels, 2D plots showing the changes in the ΔF/F as a function of time for the different ROIs. The numbering corresponds to the segmented area showing on top with lower values towards the anterior cortex and higher values at the posterior cortex and CA3 area of the hippocampus. **(B)** Left and middle panels, ΔF/F over time for the different anatomical regions (CA3, posterior cortex, medial cortex, and anterior cortex) before and after application of 60 µM CBZ. Right panels, scatter plots showing the effect in amplitude and duration for the different anatomical regions (CA3, posterior cortex, medial cortex, and anterior cortex) before and after application of 60 µM CBZ. Additional details on the statistical analysis and number of replicates for this figure are found Table 1 under the Figure 1B caption.

**Table 1.** Summary data and statistical analysis for Figures 1-7.

| **FIGURE 1** |  |  |  |  |  |  |  |
|  |  |  | ***PYR:Kcnq2*** |  | **Statistical tests and values** |  |  |
|---|---|---|---|---|---|---|---|
| **1B left panels** | CA3 | Amplit. | -CBZ 60µM 0.084 △F/F ± 0.11 S.D. | +CBZ 60µM 0.042 △F/F ± 0.05 S.D. | Mann-Whitney U test | PYR:Kcnq2 p<0.0001 | *PYR:Kcnq2*: -CBZ 60µM : n=526 events ; +CBZ 60µM: n=1524 events |
|  |  | Duration | -CBZ 60µM 3.2 s ± 5.0 S.D. | +CBZ 60µM 1.1 s ± 2.4 S.D. | Mann-Whitney U test | PYR:Kcnq2 p<0.0001 |  |
|  | Post. Cortex | Amplit. | -CBZ 60µM 0.21 △F/F ± 0.33 S.D. | +CBZ 60µM 0.11 △F/F ± 0.25 S.D. | Mann-Whitney U test | PYR:Kcnq2 p<0.0001 | *PYR:Kcnq2*: -CBZ 60µM : n=322; +CBZ 60µM: n=593 events. |
|  |  | Duration | -CBZ 60µM 5.6 s ± 4.3 S.D. | +CBZ 60µM 2.1 s ± 2.7 S.D. | Mann-Whitney U test | PYR:Kcnq2 p<0.0001 |  |
|  | Medial Cortex | Amplit. | -CBZ 60µM 0.33 △F/F ± 0.4 S.D. | +CBZ 60µM 0.13△F/F ± 0.28 S.D. | Mann-Whitney U test | PYR:Kcnq2 p<0.0001 | *PYR:Kcnq2:* -CBZ 60µM : n=86; +CBZ 60µM : n=135 events. |
|  |  | Duration | -CBZ 60µM 4.7 s ± 5.7 S.D. | +CBZ 60µM 2.9 s ± 4.2 S.D. | Mann-Whitney U test | PYR:Kcnq2 p<0.0001 |  |
|  | Anter. Cortex | Amplit. | -CBZ 60µM 0.33 △F/F ± 0.4S.D. | +CBZ 60µM 0.14△F/F ± 0.28 S.D. | Mann-Whitney U test | PYR:Kcnq2: p<0.0001 | *PYR:Kcnq2*: -CBZ 60µM : n=86; +CBZ 60µM : n=135 events |
|  |  | Duration | -CBZ 60µM 9.3 s ± 7.3 S.D. | +CBZ 60µM 6.8 s ± 6.0 S.D. | Mann-Whitney U test | PYR:Kcnq2 p=0.0003 |  |
| Data were obtained from 3 control and 3 *PYR:Kcnq2 mice.* |  |  |  |  |  |  |  |
| **FIGURE 2** |  |  |  |  |  |  |  |
|  |  |  | ***PYR:Kcnq2*** |  | **Statistical tests and values** |  |  |
| **2B left panels** | CA3 | Amplit. | -CBZ 100µM 0.16 △F/F ± 0.19 S.D. | +CBZ 100µM 0.03 △F/F ± 0.03 S.D. | Mann-Whitney U test | PYR:Kcnq2 p<0.0001 | *PYR:Kcnq2*: -CBZ 100µM : n=250 events ; +CBZ 100µM : n=1061 events |
|  |  | Duration | -CBZ 100µM 5.1 s ± 5.0 S.D. | +CBZ 100µM 0.64 s ± 1.2 S.D. | Mann-Whitney U test | PYR:Kcnq2 p<0.0001 |  |
|  | Post. Cortex | Amplit. | -CBZ 100µM 0.34 △F/F ± 0.39 S.D. | +CBZ 100µM 0.13 △F/F ± 0.25 S.D. | Mann-Whitney U test | PYR:Kcnq2 p<0.0001 | *PYR:Kcnq2*: -CBZ 100µM : n=360; +CBZ 100µM : n=392 events |
|  |  | Duration | -CBZ 100µM 4.6 s ± 3.4 S.D. | +CBZ 100µM 1.7 s ± 2.3 S.D. | Mann-Whitney U test | PYR:Kcnq2 p<0.0001 |  |
|  | Medial Cortex | Amplit. | -CBZ 100µM 0.35 △F/F ± 0.31 S.D. | +CBZ 100µM 0.01 △F/F ± 0.005 S.D. | Mann-Whitney U test | PYR:Kcnq2 p<0.0001 | *PYR:Kcnq2:* -CBZ 100µM : n=91; +CBZ 100µM : n=43 events |
|  |  | Duration | -CBZ 100µM 6.9 s ± 6.5 S.D. | +CBZ 100µM 2.0 s ± 3.1 S.D. | Mann-Whitney U test | PYR:Kcnq2 p<0.0001 |  |
|  | Anter. Cortex | Amplit. | -CBZ 100µM 0.041 △F/F ± 0.030S.D. | +CBZ 100µM 0.06△F/F ± 0.05 S.D. | Mann-Whitney U test | PYR:Kcnq2: p<0.0001 | *PYR:Kcnq2*: -CBZ 100µM : n=101; +CBZ 100µM : n=62 events |
|  |  | Duration | -CBZ 60µM 7.8 s ± 5.9 S.D. | +CBZ 60µM 3.3 s ± 4.2 S.D. | Mann-Whitney U test | PYR:Kcnq2 p<0.0001 |  |
| Data were obtained from 3 control and 3 *PYR:Kcnq2 mice.* |  |  |  |  |  |  |  |
| **FIGURE 3** |  |  |  |  |  |  |  |
|  |  |  | ***PYR:Kcnq2*** |  | **Statistical tests and values** |  |  |
| **3C** | CA3 Action potential # | +25 | -GS967 0.6 ± 0.6 S.E.M | +GS967 0.0 ± 0.0 S.E.M | Bonferroni’s Test | n.s | *PYR:Kcnq2*: -GS967: n=7 cells; +GS967: n=7 cells. |
|  |  | +50 | -GS967 2.0 ± 0.74 S.E.M | +GS967 1.7 ± 0.9 S.E.M. | Bonferroni’s Test | n.s |  |
|  |  | +75 | -GS967 2.3 ± 0.6 S.E.M | +GS967 1.1 ± 0.5 S.E.M | Bonferroni’s Test | n.s |  |
|  |  | +100 | -GS967 3.1 ± 1.0 S.E.M | +GS967 2.4 ± 0.7 S.E.M . | Bonferroni’s Test | n.s |  |
|  |  | +125 | -GS967 5.4 ± 1.3 S.E.M | +GS967 1.3 ± 0.5 S.E.M | Bonferroni’s Test | P=0.042 |  |
|  |  | +150 | -GS967 6.0 ± 1.3 S.E.M | +GS967 1.3 ± 0.3 S.E.M | Bonferroni’s Test | P=0.013 |  |
|  |  | +175 | -GS967 10.0 ± 1.7 S.E.M | +GS967 2.4 ± 0.6 S.E.M | Bonferroni’s Test | p<0.0001 |  |
|  |  | +200 | -GS967 8.0 ± 2.6 S.E.M | + GS967 2.4 ± 0.6 S.E.M | Bonferroni’s Test | P=0.0018 |  |
|  |  | +225 | -GS967 10.1 ± 2.4 S.E.M | + GS967 2.1 ± 0.3 S.E.M | Bonferroni’s Test | p<0.0001 |  |
|  |  | +250 | -GS967 12.1± 4.1 S.E.M | + GS967 2.3 ± 0.5 S.E.M | Bonferroni’s Test | p<0.0001 |  |
| Data were obtained from 3 *PYR:Kcnq2 mice.* |  |  |  |  |  |  |  |
| **FIGURE 4** |  |  |  |  |  |  |  |
|  |  |  | ***PYR:Kcnq2*** |  | **Statistical tests and values** |  |  |
| **4B left panels** | CA3 | Amplit. | -GS967 0.16 △F/F ± 0.19 S.D. | +GS967 0.03 △F/F ± 0.03 S.D. | Mann-Whitney U test | p<0.0001 | *PYR:Kcnq2*: -GS967: n=347 events; +GS967: n=536 events |
|  |  | Duration | -GS967 3.5s ± 5.1 S.D. | +GS967 1.5s ± 3.3 S.D. | Mann-Whitney U test | p<0.0001 |  |
|  | Post. Cortex | Amplit. | -GS967 0.21 △F/F ± 0.35 S.D. | +GS967 0.09△F/F ± 0.17 S.D. | Mann-Whitney U test | p<0.0001 | *PYR:Kcnq2*: -GS967: n=273; +GS967: n=380 events |
|  |  | Duration | -GS967 4.3s ± 4.5 S.D. | +GS967 1.6s ± 2.2 S.D. | Mann-Whitney U test | p<0.0001 |  |
|  | Medial Cortex | Amplit. | -GS967 0.22 △F/F ± 0.29 S.D. | +GS967 0.12△F/F ± 0.13 S.D. | Mann-Whitney U test | P=0.15 | *PYR:Kcnq2:* -GS967: n=60; +GS967: n=19 events |
|  |  | Duration | -GS967 5.9s ± 5.9 S.D. | +GS967 4.0s ± 5.0 S.D. | Mann-Whitney U test | P=0.175 |  |
|  | Anter. Cortex | Amplit. | -GS967 0.37 △F/F ± 0.43S.D. | +GS967 0.06△F/F ± 0.08 S.D. | Mann-Whitney U test | p<0.0001 | *PYR:Kcnq2*: -GS967 : n=63; +GS967: n=27 events |
|  |  | Duration | -GS967 9.1s ± 7.8 S.D. | + GS967 4.6s ± 5.6 S.D. | Mann-Whitney U test | p=0.0007 |  |
| Data were obtained from 3 control and 3 *PYR:Kcnq2 mice.* |  |  |  |  |  |  |  |
| **FIGURE 5** |  |  |  |  |  |  |  |
|  |  |  | **Control** | ***Kcnq2<sup>H228R/+</sup>*** | **Statistical tests and values** |  |  |
| **5B left panels** | CA3 | Amplit. | 0.06 ± 0.005 △F/F | 0.07 ± 0.01 △F/F | Mann-Whitney U test | P=0.45 | Control: n=16; *Kcnq2<sup>H228R/+</sup>*: n=12 hemispheres |
|  |  | Duration | 2.0 ± 0.5 s | 2.2 ± 0.5 s | Mann-Whitney U test | P=0.35 |  |
|  |  | Events/s | 0.28 ± 0.03 Hz | 0.17 ± 0.03 Hz | Welch’s test | P=0.03 |  |
|  | Post. Cortex | Amplit. | 0.13 ± 0.01 △F/F | 0.15 ± 0.01 △F/F | Welch’s test | P=0.24 | Control: n=16; *Kcnq2<sup>H228R/+</sup>*: n=12 hemispheres |
|  |  | Duration | 3.8 ± 0.6 s | 1.6 ± 0.18 s | Welch’s test | P=0.004 |  |
|  |  | Events/s | 0.09 ± 0.01 Hz | 0.16 ± 0.02 Hz | Mann-Whitney U test | P=0.01 |  |
|  | Medial Cortex | Amplit. | 0.06 ± 0.02 △F/F | 0.06 ± 0.01 △F/F | Mann-Whitney U test | P=0.38 | Control: n=16; *Kcnq2<sup>H228R/+</sup>*: n=12 hemispheres |
|  |  | Duration | 3.4 ± 1.0 s | 2.4 ± 1.0 s | Mann-Whitney U test | P=0.81 |  |
|  |  | Events/s | 0.008 ± 0.002 Hz | 0.06 ± 0.02 Hz | Mann-Whitney U test | P=0.003 |  |
|  | Anter. Cortex | Amplit. | 0.04 ± 0.01 △F/F | 0.1 ± 0.01 △F/F | Mann-Whitney U test | p<0.0006 | Control: n=16; *Kcnq2<sup>H228R/+</sup>*: n=12 hemispheres |
|  |  | Duration | 3.5 ± 0.7 s | 2.0 ± 0.3 s | Mann-Whitney U test | p=0.21 |  |
|  |  | Events/s | 0.03 ± 0.006 Hz | 0.08 ± 0.03 Hz | Mann-Whitney U test | p=0.10 |  |
| Data were obtained from 3 control and 2 *Kcnq2<sup>H228R/+</sup> mice.* |  |  |  |  |  |  |  |
| **FIGURE 6** |  |  |  |  |  |  |  |
| P/A/N refers to Picrotoxin/APV/NBQX |  |  | ***Kcnq2<sup>H228R/+</sup>*** |  | **Statistical tests and values** |  |  |
| **6B left panels** | CA3 | Amplit. | -P/A/N 0.10 △F/F ± 0.09 S.D. | + P/A/N 0.11 △F/F ± 0.09 S.D. | Mann-Whitney U test | P=0.75 | *Kcnq2<sup>H228R/+</sup>*: - P/A/N: n=817 events; + P/A/N: n=47 events |
|  |  | Duration | - P/A/N 1.4s ± 3.5 S.D. | + P/A/N 14.3s ± 11.2 S.D. | Mann-Whitney U test | p<0.0001 |  |
|  | Post. Cortex | Amplit. | - P/A/N 0.17 △F/F ± 0.12 S.D. | + P/A/N 0.24△F/F ± 0.20 S.D. | Mann-Whitney U test | P=0.16 | *Kcnq2<sup>H228R/+</sup>*: - P/A/N: n=432 events; + P/A/N: n=54 events |
|  |  | Duration | - P/A/N 2.5s ± 4.0 S.D. | + P/A/N 13.7s ± 6.04 S.D. | Mann-Whitney U test | p<0.0001 |  |
|  | Medial Cortex | Amplit. | - P/A/N 0.15 △F/F ± 0.15 S.D. | + P/A/N 0.06△F/F ± 0.03 S.D. | Mann-Whitney U test | P=0.0005 | *Kcnq2<sup>H228R/+</sup>*: - P/A/N: n=163 events; + P/A/N: n=33 events |
|  |  | Duration | - P/A/N 4.6s ± 3.3 S.D. | + P/A/N 4.2s ± 6.3 S.D. | Mann-Whitney U test | p<0.0001 |  |
|  | Anter. Cortex | Amplit. | - P/A/N 0.11 △F/F ± 0.18 S.D. | + P/A/N 0.21△F/F ± 0.26 S.D. | Mann-Whitney U test | P=0.0082 | *Kcnq2<sup>H228R/+</sup>*: - P/A/N: n=214 events; + P/A/N: n=26 events |
|  |  | Duration | - P/A/N 2.2s ± 3.4 S.D. | + P/A/N 7.0s ± 9.5 S.D. | Mann-Whitney U test | p=0.001 |  |
| Data were obtained from 2 *Kcnq2<sup>H228R/+</sup> mice.* |  |  |  |  |  |  |  |
| **FIGURE 7** |  |  |  |  |  |  |  |
|  |  |  | ***Kcnq2<sup>H228R/+</sup>*** |  | **Statistical tests and values** |  |  |
| **7B left panels** | CA3 | Amplit. | -GS967 0.09 △F/F ± 0.08 S.D. | +GS967 0.05 △F/F ± 0.03 S.D. | Mann-Whitney U test | P=0.7 | *Kcnq2<sup>H228R/+</sup>*: -GS967: n=294 events; +GS967: n=151 events |
|  |  | Duration | -GS967 1.6s ± 3.5 S.D. | +GS967 1.2s ± 1.5 S.D. | Mann-Whitney U test | P=0.011 |  |
|  | Post. Cortex | Amplit. | -GS967 0.17 △F/F ± 0.11 S.D. | +GS967 0.08△F/F ± 0.05 S.D. | Mann-Whitney U test | p<0.0001 | *Kcnq2<sup>H228R/+</sup>*: -GS967: n=276; +GS967: n=230 events |
|  |  | Duration | -GS967 1.2s ± 4.5 S.D. | +GS967 0.83s ± 0.88 S.D. | Mann-Whitney U test | P=0.0002 |  |
|  | Medial Cortex | Amplit. | -GS967 0.07 △F/F ± 0.09 S.D. | +GS967 0.05△F/F ± 0.02 S.D. | Mann-Whitney U test | P=0.81 | *Kcnq2<sup>H228R/+</sup>:* -GS967: n=53; +GS967: n=6 events |
|  |  | Duration | -GS967 1.2s ± 1.7 S.D. | +GS967 0.5s ± 0.1 S.D. | Mann-Whitney U test | P=0.007 |  |
|  | Anter. Cortex | Amplit. | -GS967 0.37 △F/F ± 0.43S.D. | +GS967 0.06△F/F ± 0.08 S.D. | Mann-Whitney U test | P=0.29 | *Kcnq2<sup>H228R/+</sup>*: -GS967 : n=33; +GS967: n=17 events |
|  |  | Duration | -GS967 2.4s ± 4.3 S.D. | + GS967 1.8s ± 2.8 S.D. | Mann-Whitney U test | p=0.90 |  |
| Data were obtained from 2 *Kcnq2<sup>H228R/+</sup> mice.* |  |  |  |  |  |  |  |

We first examined the effect of CBZ, a well-described voltage-gated sodium channel anti-convulsant that is used for patients with KCNQ2 DEE (Sands et al., 2016; Millevert et al., 2026). CBZ is a use-dependent blocker that does not discriminate among sodium channel subtypes (Mantegazza et al., 2010). Consequently, CBZ would inhibit voltage-gated sodium channels indiscriminately whether they are localized at pyramidal neurons or GABAegic interneurons. CBZ blocks both the transient and to a much lesser extent the persistent late sodium currents (Muller et al., 2024), binding with higher affinity to inactivated sodium channels (Mantegazza et al., 2010). For this work we tested two concentrations of CBZ, 60 μM and 100 μM (West et al., 2018; West et al., 2022). As **Figure 1** and **Figure 2** show, application of either 60 μM or 100 μM CBZ led to a significant decrease in neuronal calcium activity across the *Pyr:Kcnq2* slices. As expected, for the majority of our measurements the effects were dose dependent with 100 μM CBZ having greater effects than 60 μM CBZ (60 μM–100 μM is within the therapeutic range). For clarity, we first discuss our results in the hippocampal formation and then our data in the medial and anterior cortex.

**Figure 2.**
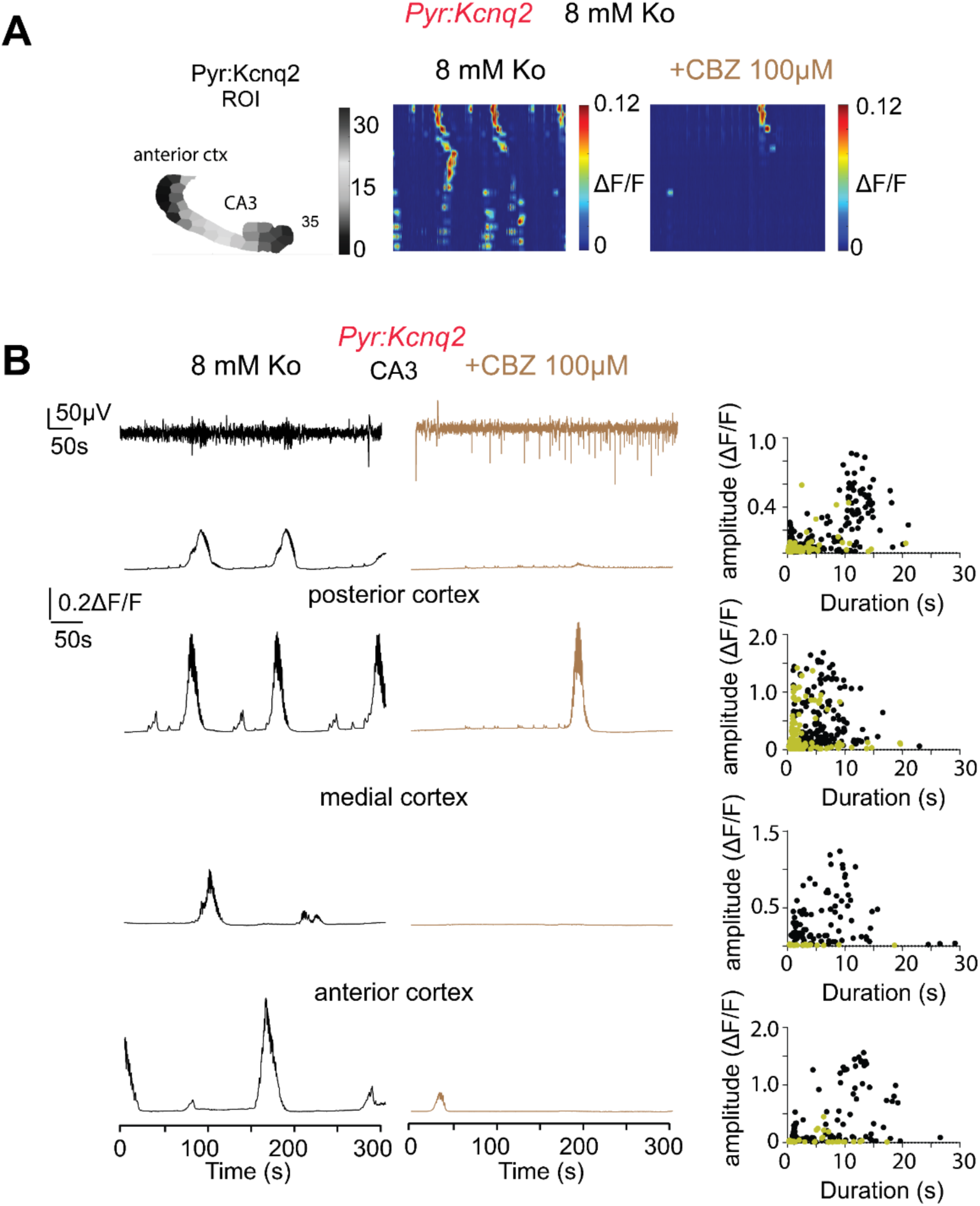
CBZ (100 µM) decrease population calcium activity in neonatal brain slices from *Kcnq2* deficient mice. **(A)** Panels showing an example of acute slices from *Pyr:Kcnq2* mice before and after 100 µM CBZ. Left panel show hemispheres segmented into regions of interest (ROI). Middle and right panels, 2D plots showing the changes in the ΔF/F as a function of time for the different ROIs. The numbering corresponds to the segmented area showing on top with lower values towards the anterior cortex and higher values at the posterior cortex and CA3 area of the hippocampus. **(B)** Left and middle panels, ΔF/F over time for the different anatomical regions (CA3, posterior cortex, medial cortex, and anterior cortex) before and after application of 100 µM CBZ. Right panels, scatter plots showing the effect in amplitude and duration for the different anatomical regions (CA3, posterior cortex, medial cortex, and anterior cortex) before and after application of 100 µM CBZ. Additional details on the statistical analysis and number of replicates for this figure are found Table 1 under the Figure 2B section.

In the CA3 region of the hippocampus, bath application of CBZ reduced the amplitude of calcium fluorescence signal. This is nicely seen in the scatter plots in right panels of **Figure 1B** and **Figure 2B**, where CBZ reduced the majority of the large events. We also noticed a decrease in the mean duration of the calcium signals, since in the presence of CBZ a greater number of smaller faster events remained **(Figure 1B, 2B)**. An additional consequence of CBZ, most notably with the lower concentration (60 μM), was that the frequency of the events increased **(Figure 1B)**. This is consistent with the notion that CBZ might reduce the ability of neurons to enter a depolarization block or reduce plateau potentials, thus increasing the ability of neurons to fire action potentials repetitively. In the posterior cortex, we found that CBZ reduced the amplitude and duration of the calcium signal, with comparable effects by 60 μM and 100 μM CBZ **(Figure 1**, **Figure 2 and Table 1)**. One exception was the frequency of the calcium events, where 100 μM CBZ had no effect whereas 60 μM increased their frequency **(Figure 1** and **Figure 2)**.

In comparison to the CA3 region of the hippocampus and the posterior cortex, application of CBZ had stronger effects in the medial and anterior cortex **(Figure 1** and **Figure 2)**. Inhibition of both the amplitude and duration of the calcium signal was robust, and the event frequency of the calcium signal was reduced rather than being enhanced **(Figure 1** and **Figure 2)**. We also measured the propagation velocity of the slow calcium waves in the absence and presence of CBZ. For each slice, we measured the propagation velocity across eight consecutive ROI pairs (Hou et al., 2021). Similar to our previous measurements, we found that the propagation velocity was 0.89 ± 0.3 mm/s (*n* = 18 hemispheres). However, in the presence of 100 μM CBZ we found that some slices had no measurable propagation velocity, whereas others had a slower or even faster velocity. In particular 30% (6/18) of the hemispheres exhibited no propagation velocity whereas in another 30% (6/18) of the hemispheres the propagation velocity slightly decreased to 0.52± 0.45 mm/s (*n* = 6 hemispheres). In the remaining slices, the propagation velocity increased to 3.4± 1.6 mm/s (*n* = 6 hemispheres), almost four times the speed we found before application of CBZ. The variable effects of CBZ on the velocity might be due to its mechanism of action, which is to shift the steady-state inactivation function of the transient sodium current to more hyperpolarized potentials, rather than selectively inhibiting the persistent late sodium current (Muller et al., 2024), which is typically enhanced in the absence of KCNQ2 channels. Thus, although CBZ was effective at dampening excitability in Pyr:Kcnq2 slices, it was an unreliable blocker for preventing propagation.

Next, we examined whether GS967/Prax-330, a pan-sodium channel blocker that preferentially inhibits the voltage-gated sodium channel persistent late sodium currents (Baker et al., 2018; Barbieri et al., 2019; Hwang et al., 2020). GS967 also reduced network excitability in slices from *Pyr:Kcnq2* mice. The rationale was that in the presence of elevated potassium *Kcnq2*-null neurons have larger persistent late sodium currents (Golomb et al., 2006; Verneuil et al., 2020), leading to greater network synchronization. Indeed, application of 2 μM GS967, reduced both the spontaneous action potential-driven depolarization in slices as well as the number of action potentials following step depolarizations (**Figure 3**). Note that the amplitude of the action potentials was minimally affected by GS967. Therefore, it was not surprising that application of GS967 reduced the calcium events across the neocortex and hippocampal formation (**Figure 4**). The reduction in the amplitude and duration of the calcium signals was qualitatively similar between CBZ and GS967 **(compare Figure 2 to Figure 4, and Table 1)**. However, GS967 prevented propagation of calcium waves in ∼50% (8/16) of the hemispheres. In an additional ∼30% (5/16) of the hemispheres we found a four-fold reduction in the propagation velocity (from 1.5± 0.59 mm/s to 0.2± 0.08 mm/s). Thus, in the majority of slices GS967 led to a large decrease in propagation velocity along with a reduction in overall excitability. We note that in the remaining slices we found an increased velocity.

**Figure 3.**
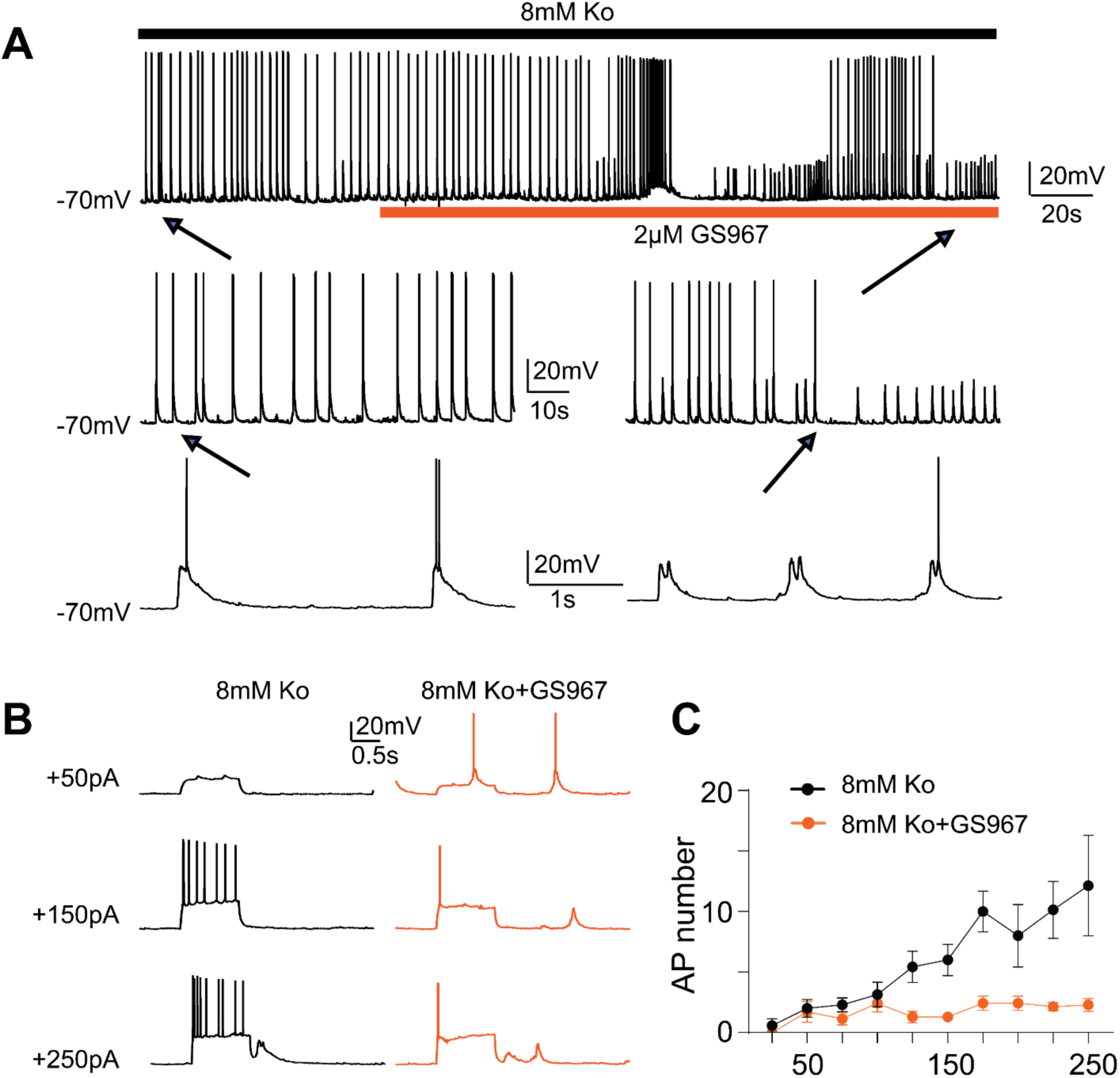
GS967 (2µM) decreases neuronal activity recorded from CA3 pyramidal neurons of *Kcnq2* knockout mice. **(A)** Panels showing whole cell recordings from CA3 pyramidal neurons in the presence and absence of 2 µM GS967. Recordings took place in the continuous presence of 8mM Ko cells were held -70 mV using DC current injections. Top panel, representative 5-minute recording. **(B)** Representative traces showing the effect of 2 µM GS967 following step depolarization (1s) of increasing current injections. **(C)** Summary graph showing the effect of GS967 to CA3 pyramidal neuron excitability. Additional details on the statistical analysis and number of replicates for this figure are found Table 1 under the Figure 3B section.

**Figure 4.**
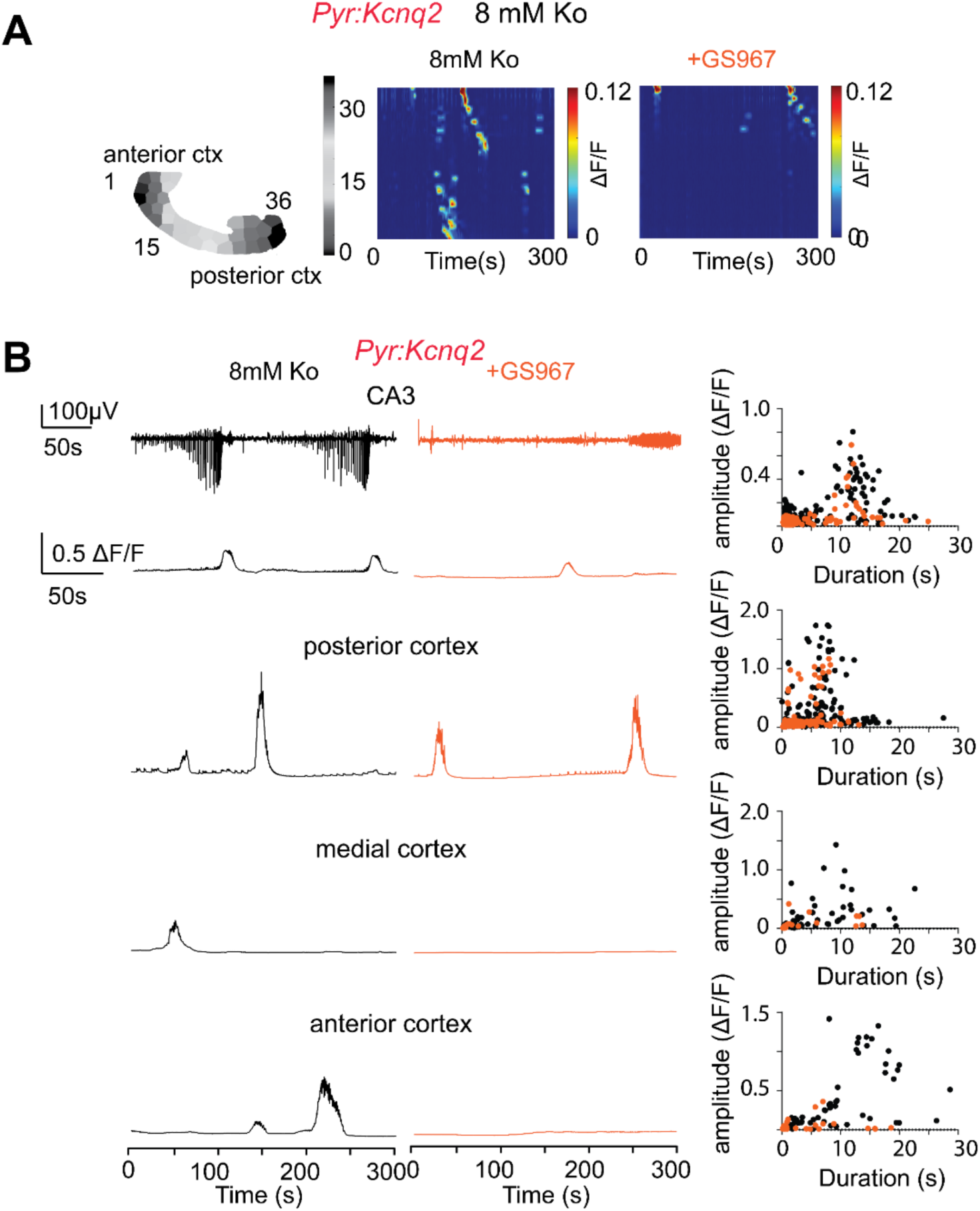
GS967 (2 µM) decrease population calcium activity in neonatal brain slices from *Kcnq2* deficient mice. **(A)** Panels showing representative recordings from *Pyr:Kcnq2* slices before and after application of 2 µM GS967. Left panel show hemispheres segmented into regions of interest (ROI). Middle and right panels, 2D plots showing the changes in the ΔF/F as a function of time for the different ROIs. The numbering corresponds to the segmented area showing on top with lower values towards the anterior cortex and higher values at the posterior cortex and CA3 area of the hippocampus. **(B)** Left and middle panels, ΔF/F over time for the different anatomical regions (CA3, posterior cortex, medial cortex, and anterior cortex) before and after application of 2µM GS967. Right panels, scatter plots showing the effect in amplitude and duration for the different anatomical regions (CA3, posterior cortex, medial cortex, and anterior cortex) before and after application of 2µM GS967. Additional details on the statistical analysis and number of replicates for this figure are found Table 1 under the Figure 4B section.

Our current data demonstrate that GS967 could be used to inhibit network activity in *Kcnq2*-null slices. But can it be effective in mice that carry *Kcnq2* pathogenic mutations? To examine this possibility, we used *Kcnq2^H228R/+^* knock-in mice that we have previously described (Springer et al., 2026). *Kcnq2^H228R/+^* does not produce KCNQ2-mediated currents when expressed in heterologous cells as a homomer. However, when KCNQ2^H228R^ is co-expressed along with KCNQ2 wild-type channels or KCNQ3 channels at a 1:1:2 ratio, it produces currents that are ∼50% of the ones measured by cells expressing wild-type channels (Vanoye et al., 2022) and less than 80% of current when expressed at a 1:1 ratio with KCNQ3 channels (Springer et al., 2026). Thus, KCNQ2^H228R^ is considered a loss-of-function variant that acts as a dominant negative.

KCNQ2^H228R^ has been identified in patients with KCNQ2 DEE (Benetou et al., 2019; Vanoye et al., 2022). *Kcnq2^H228R/+^* mice survive to adulthood with 50% of male mice dying pre-maturely, likely due to SUDEP (Springer et al., 2026). To examine whether neonatal excitability is altered in these mice, we crossed them with our *Emx1-cre::PC-G5-tdT* mice. These *Emx1-cre::PC-G5-tdT:: Kcnq2^H228R/+^* mice survive, allowing us to directly compare the effects of this dominant-negative variant with our conditional *Kcnq2* knockout mice.

We repeated the same experiments as with *Kcnq2* null mice. That is, we measured calcium activity from glutamatergic neurons across the forebrain. We supplemented the aCSF with 8 mM extracellular potassium to measure activity and, as **Figure 5** shows, we detected calcium events across the forebrain in a multifocal and spreading manner. However, we found some differences between the *Kcnq2^H228R/+^* and *Pyr:Kcnq2* mice. For instance, we did not find significant changes in the amplitude of the calcium evens in the CA3 region, posterior cortex, or medial cortex **(Figure 5)**. The anterior cortex was the only region that showed elevated calcium amplitudes **(Figure 5B-C)**. Similarly, we only found a change in the duration of the calcium events in the posterior cortex. Although the amplitude and duration of the calcium events did not differ across regions, the frequency of the calcium events was altered **(Figure 5C)**. One main difference between *Kcnq2^H228R/+^* and *Pyr:Kcnq2* mice is that *Pyr:Kcnq2* mice lack *Kcnq2* only in excitatory neurons, whereas in *Kcnq2^H228R/+^* knock-in mice, both glutamatergic and GABAergic cells carry a dysfunctional KCNQ2 channel, cell-types whose activity depends on KCNQ2 levels (Soh et al., 2018; Hou et al., 2023). Thus, it is not surprising that we could not recapitulate all of the effects seen in the *Kcnq2* conditional knockout mice.

**Figure 5.**
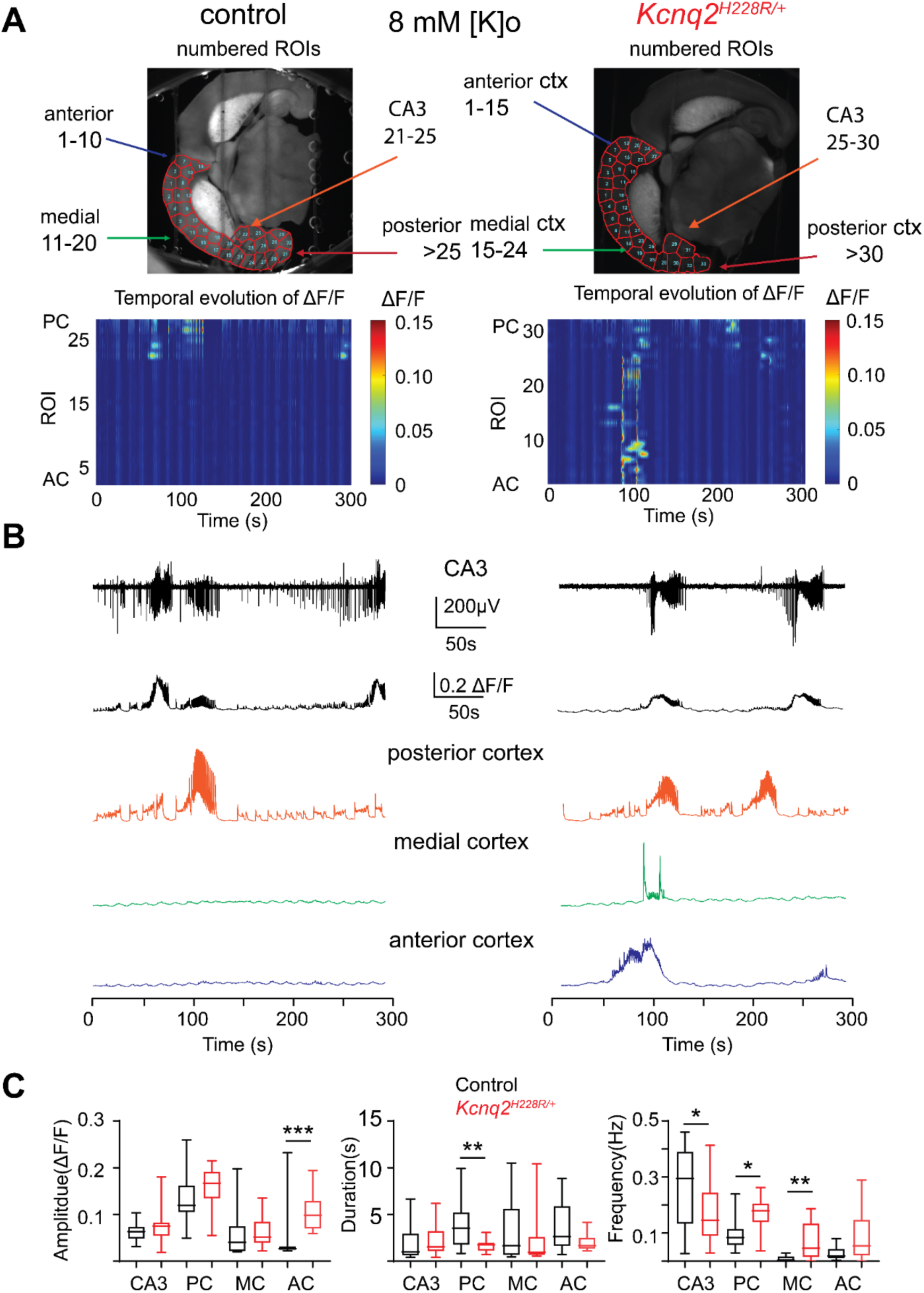
*Kcnq2^H228R/+^* leads to pyramidal neuron network hyperexcitability across the forebrain in the presence of 8mM Ko. **(A)** Top panels showing two examples of acute slices from control and *Kcnq2^H228R/+^* mice with one hemisphere segmented into regions of interest (ROI). Below, 2D plots showing the changes in the ΔF/F as a function of time for the different ROIs. The numbering corresponds to the segmented area showing on top with lower values towards the anterior cortex and higher values at the posterior cortex and CA3 area of the hippocampus. **(B)** Temporal evolution of LFPs recorded in the CA3 region of the hippocampus as well as temporal evolution of ΔF/F across multiple ROIs representing different forebrain anatomical areas (CA3 region of the hippocampus, posterior, medial, and anterior cortex) is shown. **(C)** Summary graphs showing the effect of *Kcnq2^H228R/+^* mutation to the amplitude (ΔF/F), duration(s), and frequency (Hz) as box plots of the calcium events for different anatomic regions. MC: medial cortex, PC: posterior cortex, AC: Anterior cortex. Detailed data and statistics showing under Table 1 figure 5B section.

Despite these differences, application of synaptic blockers did not eliminate calcium activity in slices from *Kcnq2^H228R/+^* **(Figure 6)**; a finding similar to our previous work using *Kcnq2* pyramidal neuron knockout mice (Hou et al., 2021). Not surprisingly, then, application of GS967 reduced the excitability of slices from *Kcnq2^H228R/+^* mice **(Figure 7)**, suggesting that GS967 could be effective in mice carrying *Kcnq2* pathogenic variants and that the non-synaptic mechanism identified using *Kcnq2* knockout mice is also present in *Kcnq2* knock-in mice.

**Figure 6.**
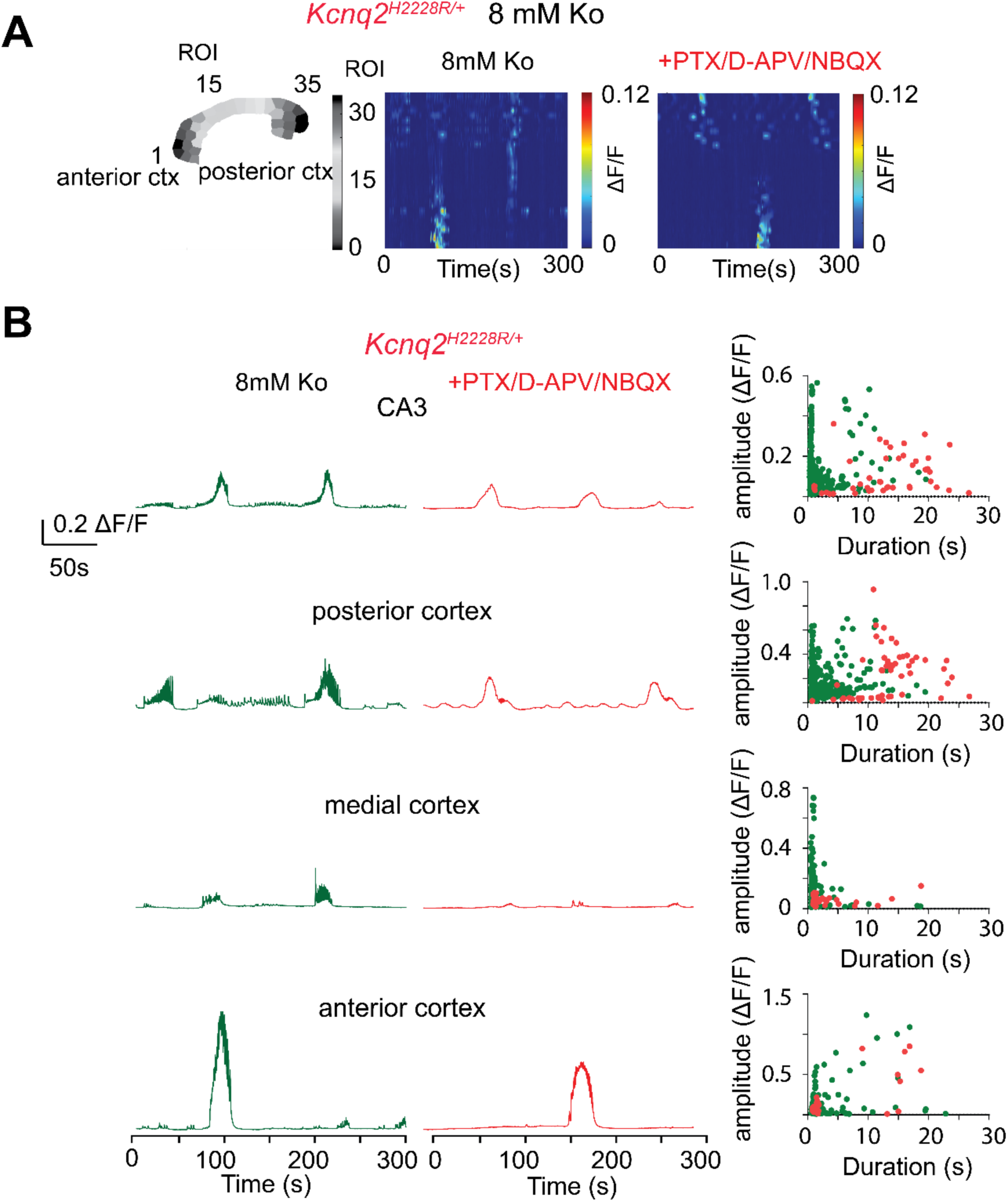
Calcium activity of *Kcnq2^H228R/+^* slices are maintained in the presence of fast excitatory transmission blockers. **(A)** Panels showing an example of acute slices from *Kcnq2^H228R/+^* mice before and after 50µM PTX, 25µm D-APV, and 25 µM NBQX (P/A/N). Left panel show hemispheres segmented into regions of interest (ROI). Middle and right panels, 2D plots showing the changes in the ΔF/F as a function of time for the different ROIs. The numbering corresponds to the segmented area showing on top with lower values towards the anterior cortex and higher values at the posterior cortex and CA3 area of the hippocampus. **(B)** Left and middle panels, ΔF/F over time for the different anatomical regions (CA3, posterior cortex, medial cortex, and anterior cortex) before and after application of P/A/N. Right panels, scatter plots showing the effect in amplitude and duration for the different anatomical regions (CA3, posterior cortex, medial cortex, and anterior cortex) before and after application of P/A/N. Additional details on the statistical analysis and number of replicates for this figure are found Table 1 under the Figure 6B section.

**Figure 7.**
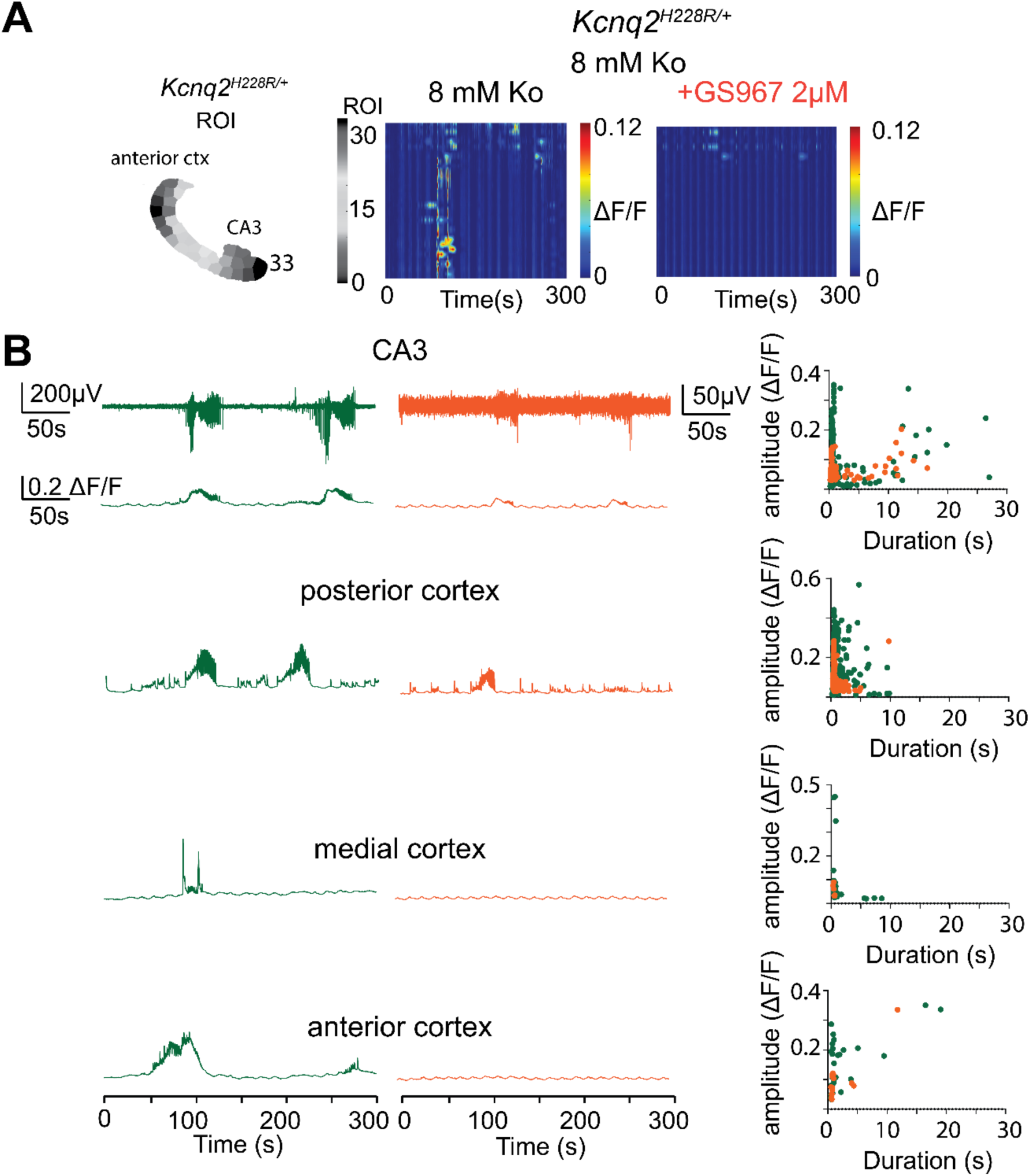
GS967 (2 µM) decrease population calcium activity in neonatal brain slices from *Kcnq2^H228R/+^* knock-in mice. **(A)** Panels showing an example of acute slices from *Kcnq2^H228R/+^* mice before and after 2 µM GS967. Left panel show hemispheres segmented into regions of interest (ROI). Middle and right panels, 2D plots showing the changes in the ΔF/F as a function of time for the different ROIs. The numbering corresponds to the segmented area showing on top with lower values towards the anterior cortex and higher values at the posterior cortex and CA3 area of the hippocampus. **(B)** Left and middle panels, ΔF/F over time for the different anatomical regions (CA3, posterior cortex, medial cortex, and anterior cortex) before and after application of 2µM GS967. Right panels, scatter plots showing the effect in amplitude and duration for the different anatomical regions (CA3, posterior cortex, medial cortex, and anterior cortex) before and after application of 2µM GS967. Additional details on the statistical analysis and number of replicates for this figure are found Table 1 under the Figure 7B section.

## Discussion

We previously found that deletion of KCNQ2 channels from pyramidal neurons leads to multi-focal activity across the neonatal forebrain, an effect that is most prominent when slices are superfused with elevated extracellular potassium (Hou et al., 2021; Hou et al., 2023). We propose that in the absence of KCNQ2 channels neonatal neurons depolarize, due the presence of an unabated persistent sodium current. Although many voltage-gated sodium channels will inactivate, a portion of these channels stay open, promoting runaway activity. This current maintains neurons at a depolarized membrane potential, leading to opening of voltage-gated calcium channels and voltage-gated potassium channels. The persistent activation of potassium channels leads to a further efflux of potassium and potassium diffusion to neighboring cells. This, along with gap junctional electrical coupling (Peinado, 2001), leads to a wave of spreading depolarization in the hippocampus and neocortex **(Figure 8)**. Consistent with this model, application of the voltage-gated sodium channel blockers CBZ and GS967 dampened neuronal excitability. Importantly, GS967 was able to reduce neuronal excitability in *Kcnq2* knock-in mice as well, suggesting this mechanism is present across different *Kcnq2* mouse models.

**Figure 8.**
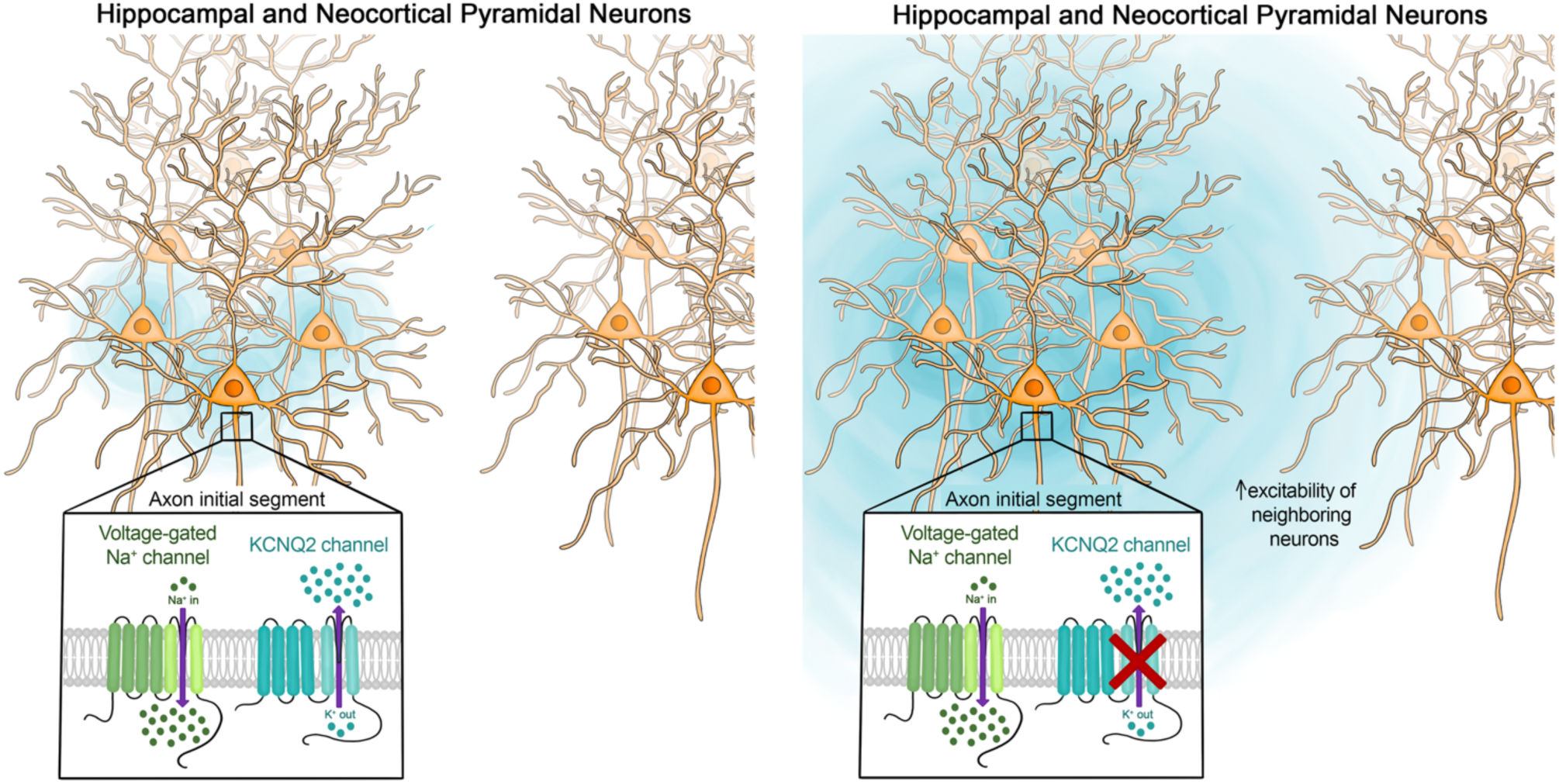
Loss of KCNQ2 leads to aberrant sodium channel activity. Illustration showing that, in the absence of KCNQ2 channels, persistent sodium channel activity would depolarize neurons, leading to a buildup of extracellular potassium and the recruitment of a larger group of neurons. Illustration was produced by Dr. Rebecca Oramas.

## KCNQ2 and persistent sodium currents

It is becoming increasingly apparent that one of the main functions of KCNQ2 channels is to counteract the activity of the persistent sodium current (Golomb et al., 2006; Verneuil et al., 2020). Upon depolarization and depending on the rate of depolarization some voltage-gated sodium channels remain open, further depolarizing the membrane potential (Carter et al., 2012). We propose that KCNQ2 channels counteract this depolarization and prevent the development of plateau potentials, consistent with earlier studies (Golomb et al., 2006). Additionally, persistent sodium currents can also be activated at subthreshold membrane potentials. Consequently, voltage-gated potassium channels active at rest, like KCNQ2 channels, act to counteract the ongoing depolarization of the subthreshold persistent sodium currents (Golomb et al., 2006; Verneuil et al., 2020). Consistent with this model, when either pharmacologically blocking KCNQ channels or expressing KCNQ2 pathogenic variants in neurons, persistent sodium currents are unabated, leading to plateau potentials, hyperexcitability and hypersynchrony (Yue and Yaari, 2004; Golomb et al., 2006; Abidi et al., 2015; Verneuil et al., 2020). This would explain why application of synaptic blockers did not prevent the large and propagating calcium activity found in either *Kcnq2* knockout or *Kcnq2^H228R/+^* knockin mice. In contrast, application of TTX fully eliminated this activity (Hou et al., 2021) and as shown here partially depressed by the sodium channel blockers.

We should also note that the effects of sodium channels blockers varied across the cortex and hippocampal formation. For instance, activity in the anterior cortex was more responsive to sodium channel blockers than activity in the posterior cortex, where the recordings most likely reflect activity in the entorhinal cortex. This suggests that sodium channel activity may be necessary to initiate persistent activity (since TTX fully blocks it), while other mechanisms, such as non-selective cationic channel activity (Egorov et al., 2019) or distinct patterns of network connectivity (Namiki et al., 2013), may sustain it.

### KCNQ2 deficiency increases neuronal excitability early in development

Our recordings in *Kcnq2^H228R/+^* knockin mice also show that reduced KCNQ2 channel function increases neuronal network excitability within the first 10 days of life. This is consistent with previous work from multiple groups showing that KCNQ2 channels help keep neuronal excitability in check early in development, both in mouse models and in human neurons carrying KCNQ2 loss of function variants (Peters et al., 2005; Singh et al., 2008; Milh et al., 2020; Simkin et al., 2021; Abreo et al., 2025; Simkin et al., 2025; Dirkx et al., 2026). Later in development, intrinsic excitability and M-current density returned to control levels (Biba-Maazou et al., 2022; Springer et al., 2026), even though network excitability increased leading to seizures in mice (Milh et al., 2020; Springer et al., 2026). How intrinsic excitability and M-current density recover, while KCNQ2/3 protein levels are reduced is unclear, but it might relate to KCNQ2 mislocalization and trafficking changes between KCNQ2 variants and wild-type KCNQ2 channels (Springer et al., 2026).

Closer examination of our data also shows that reduced KCNQ2 channel function affects forebrain regions differently. In the *Kcnq2* conditional knockout mice, deleting *Kcnq2* from forebrain excitatory neurons increased activity in hippocampus and posterior cortex under baseline conditions, with substantial increases across all cortical subregions when extracellular potassium was elevated (Hou et al., 2021). One major difference between the two models is that the H228R variant is expressed in both excitatory and GABAergic neurons. We previously showed that deleting *Kcnq2* from GABAergic interneurons during the first postnatal week increased their population activity (Hou et al., 2023). Increased GABAergic neuron activity could help counterbalance the increased glutamatergic activity and reduce network excitability in the *Kcnq2^+/H228R^* knockin mice. Indeed, when we deleted *Kcnq2* in both excitatory and GABAergic neurons simultaneously, the mice lived longer than those in which *Kcnq2* was deleted only in excitatory neurons (data not shown).

### KCNQ2 and Nav1.2 activity

KCNQ2 channels are not the only ion channels that show robust expression in developing neurons. Nav1.2 channels are also highly expressed in the neonatal brain (Ogiwara et al., 2018). Recent studies have shown that Nav1.2 channel levels dictate neuronal excitability in prefrontal P4 cortical neurons (Spratt et al., 2019). In developing neurons, Nav1.2 channels contribute not only to the fast activation sodium current that drives action potential spiking but also to the persistent late sodium current that drive neurons towards action potential threshold and bursting (Spratt et al., 2019). Here, we found that *Kcnq2* deletion from excitatory neurons leads to hyperexcitability primarily driven by voltage-gated sodium channels, possibly Nav1.2 channels. Nav1.2 channels, like KCNQ2 channels, are expressed in the axon perinatally (Ogiwara et al., 2018; Spratt et al., 2021); thus, KCNQ2 deletion could lead to aberrant Nav1.2 activity. Indeed, in pilot experiments using the Nav1.2-specific toxin Phrixotoxin-3, we found that its application reduced network excitability in *Pyr:Kcnq2* slices (data not shown). Additionally, Nav1.2 gain-of-function pathogenic variants also lead to neonatal epileptic encephalopathy (Sanders et al., 2018), such as Ohthara syndrome, which is also associated with KCNQ2 loss-of-function variants (Weckhuysen et al., 2012; Weckhuysen et al., 2013). Thus, we propose a model in which KCNQ2 channel activity in the developing brain keeps Nav1.2 activity under control. This model is consistent with an earlier report showing that a mild loss-of-function KCNQ2 variant exacerbated the effects a mild Nav1.2 gain-of-function variant in mice (Kearney et al., 2006).

### GS967/Prax-330 and KCNQ2 DEE

Our work also informs additional therapeutic interventions for patients with KCNQ2 DEE. Currently, KCNQ2 loss-of-function variants can lead to abnormal electroencephalogram patterns, seizures, and cognitive decline (Weckhuysen et al., 2012; Weckhuysen et al., 2013; Berg et al., 2021; Potashman et al., 2025; Maclaine et al., 2026). Current treatments do not adequately control many of the symptoms of KCNQ2 DEE in patients. Although progress has been made through the administration of pan-sodium channel blockers like CBZ, many patients still exhibit a poor prognosis (Sands et al., 2016; Cornet et al., 2018; Millevert et al., 2026). Here, we propose that a compound like GS967 might be better suited for patients with KCNQ2 DEE. GS967 has been successfully used in some epilepsy models, most notably in *Scn8a* gain-of-function mice (Baker et al., 2018; Wengert et al., 2019; Lyu et al., 2026). These mice have increased late sodium currents, driving seizures and premature lethality. Application of GS967 both *ex vivo* and *in vivo* led to substantial improvement in their excitability. The advantage of GS967 over conventional use-dependent blockers is its propensity to target the late sodium currents (Mason and Cummins, 2020; Muller et al., 2024). This could be beneficial to patients with KCNQ2 DEE. Mice with dysfunctional KCNQ2 channels have seizures followed by spreading depolarization (Aiba and Noebels, 2021). Thus, GS967 might be an effective compound for preventing spreading depolarization in KCNQ2 DEE patients and animal models.

